# DeepDECONV: Transformer-Based Decoding of Transcriptional Dynamics from Live-Cell Nascent RNA Signals

**DOI:** 10.64898/2026.12.21.775816

**Authors:** Shihe Zhang, Xiaoxuan Yang, Huihan Bao, Baohui Chen, Heng Xu

**Affiliations:** School of Physics and Astronomy, Shanghai Jiao Tong University, 200240 Shanghai, China; Institute of Natural Sciences, Shanghai Jiao Tong University, 200240 Shanghai, China; Bone Marrow Transplantation Center of the First Affiliated Hospital and Department of Cell Biology, Zhejiang University School of Medicine, 310058 Hangzhou, China

## Abstract

Signals from live-cell nascent RNA imaging encode transcription initiation and single-RNA synthesis and processing dynamics at individual gene loci, but recovering these dynamics has been limited by the unknown temporal contribution of individual nascent RNAs. Here we present DeepDECONV, a Transformer-based computational framework that jointly infers transcription initiation event series and the otherwise inaccessible single-RNA contribution function directly from live-cell fluorescence trajectories. DeepDECONV accurately reconstructs transcription initiation and single-RNA dynamics, substantially outperforming conventional approaches in both accuracy and computational efficiency. Across multiple biological datasets, it further uncovers core-promoter-dependent initiation dynamics, initiation–elongation coupling consistent with polymerase congestion, and kinetic signatures of co-transcriptional splicing. DeepDECONV therefore provides a versatile framework for dissecting kinetic mechanisms of transcriptional regulation beyond promoter switching in living cells.

## Introduction

Recent advances in live-cell RNA imaging have enabled direct visualization of transcriptional activity at individual gene loci^1–4^. By labeling nascent transcripts with systems such as MS2 and PP7, these approaches generate continuous fluorescence trajectories that have revealed promoter-state transitions, transcriptional bursting, and temporal regulation of gene expression^2–6^. However, resolving the underlying kinetics of transcription initiation, elongation, RNA processing, and termination from these fluorescence trajectories remains challenging because the signal at a transcription site does not directly report the contribution of a single nascent transcript. Instead, it reflects a noisy convolution of contributions from multiple nascent transcripts initiated at different times (Fig. 1a). Deconvolving such a signal poses an underdetermined inverse problem because the time-dependent contribution of a single nascent transcript is generally not directly measurable. Existing approaches therefore typically assume a predefined contribution function based on reporter design and infer the transcription initiation sequence through genetic-algorithm-based optimization^6–9^. This makes them sensitive to model misspecification, computationally expensive, and difficult to generalize across experimental settings.

**Fig. 1.**
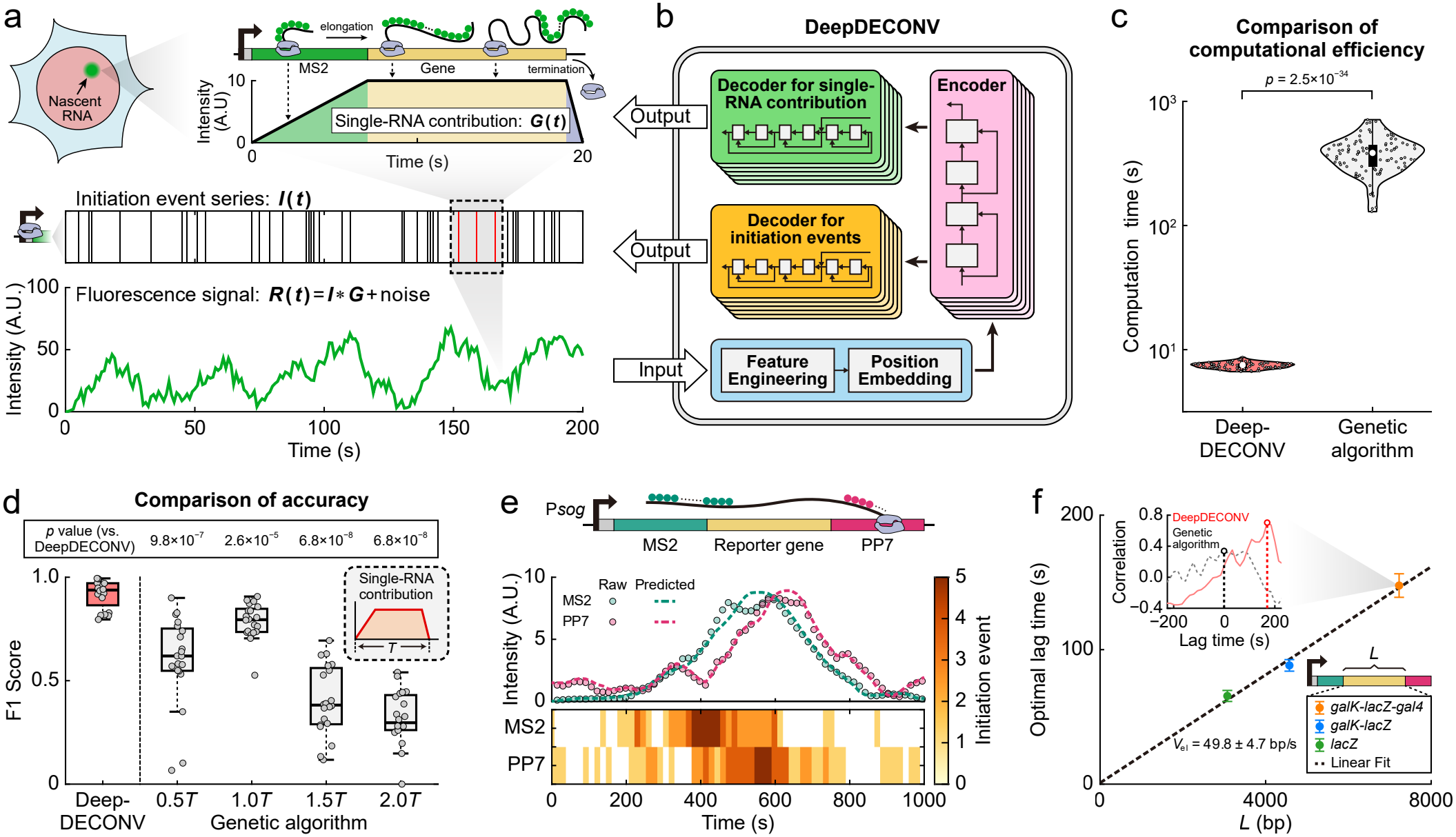
| DeepDECONV architecture and performance. **a**, Schematic of live-cell nascent RNA imaging. The observed fluorescence trajectory, *R*(*t*), is a noisy convolution of the transcription initiation event series, *I*(*t*), and the single-RNA contribution function, *G*(*t*). **b**, Schematic of the DeepDECONV architecture. **c−d**, Benchmark comparison of DeepDE-CONV with conventional genetic-algorithm-based method in computational efficiency (**c**, *n* = 100 per group) and accuracy (**d**, *n* = 20 per group). Center lines, boxes, and whiskers in **d** indicate the median, interquartile range (IQR), and 1.5×IQR, respectively. *P* values were calculated using a two-sided Wilcoxon rank-sum test. **e**, Application of DeepDECONV to experimental data. Top, schematic of the MS2/PP7 dual-color reporter. Middle, representative MS2 and PP7 fluorescence trajectories with DeepDECONV reconstruction. Bottom, transcription initiation event inferred from the MS2 and PP7 signals. **f**, The optimal time shift between MS2- and PP7-inferred initiation event series was extracted from the peak of their cross-correlation function and plotted as the mean ± s.e.m. against the inter-label genomic distance. *n* = 5606 single-cell trajectories across three reporter constructs. Inset, compari-son of DeepDECONV with conventional genetic-algorithm-based method for extracting the optimal time shift from the trajectories shown in **e**.

Here we develop DeepDECONV, a Transformer-based computational framework that jointly infers transcription initiation dynamics and the time-dependent contribution of individual nascent RNAs directly from live-cell fluorescence trajectories, without requiring a prespecified single-RNA contribution function. Benchmarking with synthetic data and dual-color MS2/PP7 measurements showed that DeepDECONV substantially outperforms conventional approaches in both accuracy and computational efficiency. Applying the framework to published live-cell imaging datasets further resolved promoter-specific initiation kinetics, initiation-dependent nascent-RNA synthesis dynamics, and co-transcriptional RNA processing kinetics that are difficult to access with conventional methods. Together, these results establish DeepDECONV as an accurate, efficient, and versatile framework for dissecting kinetic mechanisms of transcriptional regulation beyond promoter-state transitions.

## Results

### DeepDECONV jointly decodes transcription initiation and single-RNA dynamics

To simultaneously infer the latent transcription initiation and single-RNA synthesis and processing dynamics, DeepDECONV treats live-cell nascent RNA signals as a language and employs a Transformer-based architecture comprising a shared self-attention encoder and two task-specific decoders (Fig. 1b, Supplementary Fig. 1, see Methods). Following feature engineering and positional encoding of the nascent RNA signal from a single gene locus, the two decoders infer the transcription initiation sequence and the single-RNA contribution function, respectively. Benchmarking on simulated datasets with diverse noise amplitudes showed that DeepDECONV accurately and robustly reconstructed both initiation time series and the single-RNA contribution function (Supplementary Fig. 2). In contrast, the performance of the conventional genetic optimization-based method was highly sensitive to the accuracy of the prespecified contribution function and required ∼100-fold greater computation time^7^ (Fig. 1c−d). These results highlight the potential of DeepDECONV as an efficient and adaptable framework for analyzing complex live-cell nascent RNA data.

To assess DeepDECONV on experimental data, we reanalyzed a published dual-color MS2/PP7 live-imaging dataset from *Drosophila* embryos^10^, in which the two labeling sequences were inserted near the 5’ and 3’ ends of the reporter gene, respectively (Fig. 1e). Here, the MS2 and PP7 signals should arise from the same transcription initiation events and differ primarily by a temporal offset determined by the genomic distance between the two labeling sequences. Consistently, the MS2- and PP7-inferred initiation event series from the same gene locus showed similar temporal patterns separated by a time shift, whereas the conventional method failed to recover this time-shifted correspondence (Fig. 1f, Supplementary Fig. 3, see Methods). Across constructs, the inferred time shift scaled linearly with inter-label distance (Fig. 1f), yielding an estimated polymerase elongation speed of ∼50 bp/s, consistent with prior studies^10,11^. The inferred contribution functions also yielded comparable elongation speeds, and the MS2 functions lasted longer than their PP7 counterparts, in line with the more upstream position of MS2 within the gene (Supplementary Fig. 3). Together, these results validate DeepDECONV for recovering both transcription initiation dynamics and single-RNA trajectories from live-cell nascent RNA signals.

### DeepDECONV resolves promoter-specific initiation and initiation-dependent RNA synthesis dynamics

We next applied DeepDECONV to resolve promoter-specific transcription initiation kinetics by reanalyzing published data from two *snail* (*sna*) promoter-driven MS2 reporters in *Drosophila* embryos^6^. DeepDECONV inferred significantly faster transcription initiation from the wild-type *sna* promoter than from a TATA-box mutant promoter (Figs. 2a−b), consistent with previous reports^6,12^. Survival function analysis of inter-initiation intervals further revealed three characteristic timescales for both promoters, indicating three-state telegraph kinetics^6,7,13^ (Fig. 2c, see Methods). Fitting this kinetic model indicated that the TATA-box mutation primarily reduced the transition rate from the basal inactive promoter state to an intermediate state, with minor effects on other state-transition rates and the active-state initiation rate (Fig. 2c, see Methods). Such quantitative mechanistic resolution of TATA-box function was difficult to achieve with previous analyses, highlighting DeepDECONV’s ability to uncover promoter-sequence effects on transcription initiation kinetics.

**Fig. 2.**
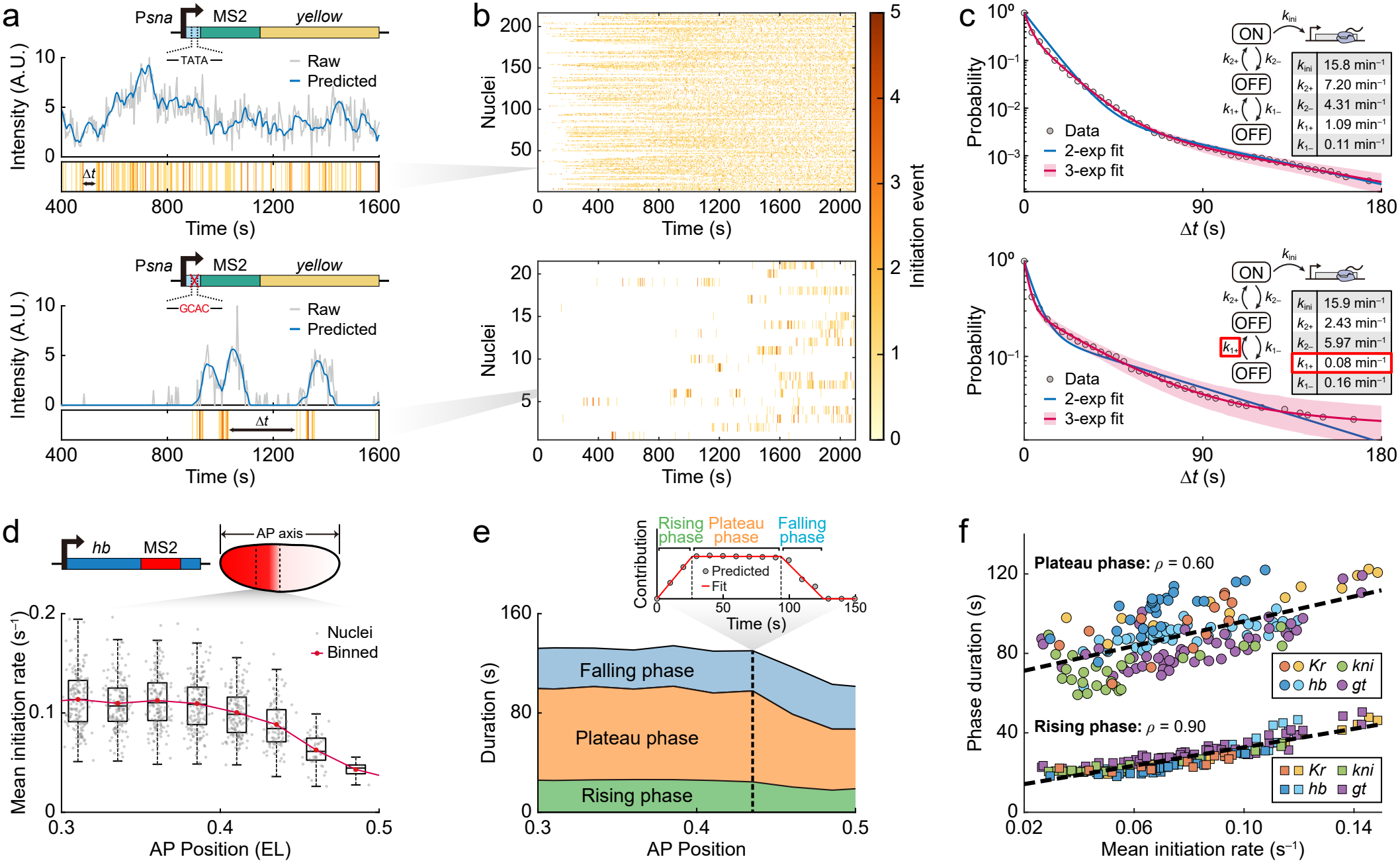
| DeepDECONV uncovers promoter-specific initiation kinetics and nascent RNA synthesis dynamics. **a,** Representative nascent RNA fluorescence trajectories and DeepDE-CONV-inferred initiation event series for MS2-tagged wild-type and TATA-box mutant *sna* promoter reporters. **b**, Inferred initiation event series across multiple nuclei for the two *sna* promoter reporters shown in **a**. **c**, Survival functions of inter-initiation intervals for the two *sna* promoter reporters shown in **b** were fitted with multi-exponential functions to infer the three-state promoter kinetics, respectively (insets). Shadings indicate bootstrap confidence intervals. **d**, Mean transcription initiation rate of a *hb* 3’UTR MS2 knock-in reporter as a function of nuclear position along the AP axis of the embryo. Results were derived from *n* = 5131 single-cell trajectories. **e**, Single-RNA contribution function inferred from each nascent RNA fluorescence trajectory was fitted to a trapezoidal shape (inset), whose duration was plotted against nuclear position along the AP axis of the embryo. **f**, Relationships between the mean transcription initiation rate and the durations of the rising and plateau phases of the single-RNA contribution function across six reporters from four gap genes. Each point represents the mean value at one AP position for one reporter. *ρ* denotes the Pearson correlation coefficient. Results were derived from *n* = 69015 single-cell trajectories. Reporter details are provided in **Methods**. *P* values were calculated using a two-sided Wilcoxon rank-sum test. **d**, Center lines, boxes, and whiskers indicate the median, interquartile range (IQR), and 1.5×IQR, respectively.

Beyond initiation kinetics, the inferred single-RNA contribution function provides access to previously underexplored nascent RNA synthesis dynamics that may vary with regulatory context. To test whether DeepDECONV could resolve such variation, we reanalyzed published live-imaging data from an MS2 reporter of the *Drosophila* gap gene *hunchback* (*hb*), whose activity varies along the anterior-posterior (AP) axis of the embryo^9^ (Fig. 2d). The inferred single-RNA contribution function, particularly its rising and plateau phases, lengthened systematically with initiation level along the AP axis, indicating slower polymerase progression under high initiation flux (Fig. 2e). A similar antagonism between transcription initiation and elongation was also observed across multiple gap genes (Fig. 2f, Supplementary Fig. 4), quantitatively revealing a general polymerase-congestion effect^10^. Such effect is difficult to resolve with conventional analysis methods relying on prespecified single-RNA contribution functions, highlighting the unique power of DeepDECONV to uncover complex nascent RNA synthesis dynamics *in vivo*.

### DeepDECONV resolves co-transcriptional splicing kinetics

In addition to elongation dynamics, the single-RNA contribution function can also report nascent RNA processing kinetics. To demonstrate this capability, we reanalyzed MS2 signals from an intron-tagged *LMNA* gene (∼59 kbp) in human HeLa cells^14^ (Fig. 3a). Interpreting such intron-derived signals in long mammalian genes remains challenging because intron removal can occur co-transcriptionally, whose kinetics are not well understood^4,15^. DeepDECONV inferred a corresponding single-RNA contribution function with a total duration of only ∼120 s, far shorter than the ∼500 s required to transcribe the downstream ∼25.5-kbp region (Fig. 3b), indicating co-transcriptional splicing of the tagged intron. Specifically, the falling phase exhibited a slow exponential decay rather than the sharp decline observed for exon-tagged reporters (Figs. 3b−c), indicating a Poissonian splicing process with a rate of ∼3 min^−1^, in line with previous speculations^15^. Moreover, before this exponential decay, the contribution function showed a ∼50-s plateau following intron synthesis (Fig. 3b), indicating a pre-splicing intron dwell period that has been difficult to quantify directly from live-cell nascent RNA signals. These findings demonstrate that DeepDECONV can resolve RNA processing dynamics beyond conventional exon-tagged signals.

**Fig. 3.**
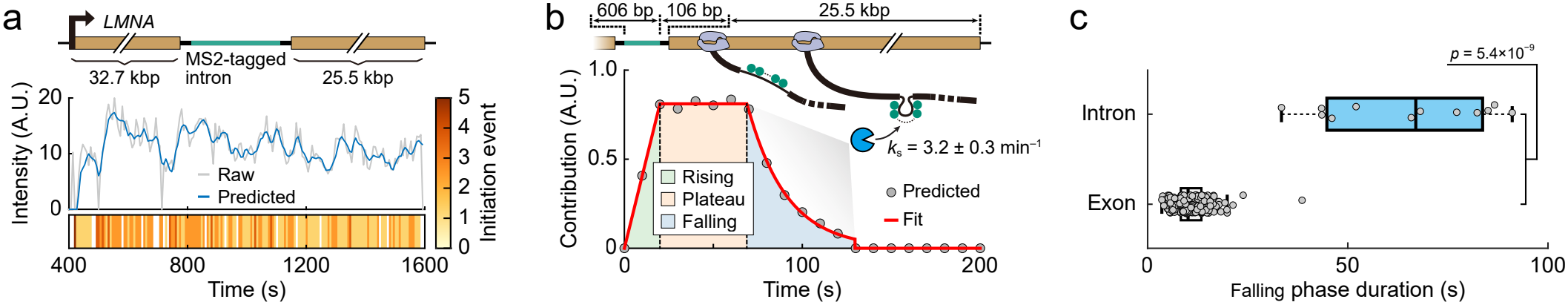
| DeepDECONV resolves kinetic signatures of co-transcriptional splicing. **a**, Representative fluorescence trajectory and DeepDECONV-inferred initiation event series for an endogenous *LMNA* gene tagged with intronic MS2 sequences in human HeLa cells. **b**, Single-RNA contribution function inferred from the trajectory shown in **a** was fitted with a piecewise function containing an exponentially decaying falling phase, revealing the kinetics of co-transcriptional splicing (inset). **c**, Comparison of falling-phase durations between the intron-tagged reporter (*n* = 12 single-cell trajectories) and pooled exon-tagged reporters. *P* values were calculated using a two-sided Wilcoxon rank-sum test. **c**, Center lines, boxes, and whiskers indicate the median, IQR, and 1.5×IQR, respectively.

## Discussion

DeepDECONV provides an accurate and efficient deep-learning framework for decoding transcriptional dynamics from live-cell nascent RNA fluorescence trajectories without requiring a prespecified single-RNA contribution function. It not only outperforms conventional approaches in reconstructing initiation time series but also makes the single-RNA contribution function an informative probe of nascent-RNA synthesis and processing, which have been difficult to access in living single cells. This enabled us to determine how core-promoter variation alters initiation kinetics, how initiation flux affects elongation, and how co-transcriptional splicing proceeds over time across multiple biological systems. These results establish DeepDECONV as a versatile platform for dissecting regulatory mechanisms beyond promoter-state dynamics.

While DeepDECONV performs robustly across a range of noise levels, its accuracy ultimately depends on signal quality and the temporal resolution of the measurements, whose improvements will be key to further enhancing its performance. In addition, the performance of DeepDECONV may be affected when applied to reporter architectures or processing regimes that differ substantially from those represented in the training data. Expanding the training space and validating the framework across additional experimental systems should therefore further improve its generalizability. Moreover, representing the transcription-site fluorescence signal as a convolution of the initiation time series and a fixed single-RNA contribution function implicitly assumes that all nascent RNAs follow identical synthesis and processing dynamics. Transcript-to-transcript fluctuations are therefore absorbed into the noise term in the current framework, which may impose an intrinsic limit on inference accuracy. Explicitly modeling such variability in future extensions could further improve performance while providing access to molecular noise in RNA synthesis and processing. Beyond nascent RNA imaging, extending this framework to other molecular readouts, such as single-cell protein trajectories, may deepen single-molecule understanding of complex biochemical network dynamics.

## Methods

### Experimental datasets for analysis

Four single-cell live-imaging nascent RNA datasets from previous studies were reanalyzed in this work: (1) An MS2/PP7 dual-color reporter dataset from Keller et al. was used to validate the performance of DeepDECONV^10^. This dataset comprised 5606 single-cell fluorescence trajectories from three *short gastrulation* (*sog*) promoter-driven reporter genes of different lengths, each carrying MS2 and PP7 stem-loop cassettes at the 5’ and 3’ ends, respectively. Specifically, it included 2088 trajectories from P*sog*-*MS2-galK-lacZ-Gal4-PP7*, 1875 trajectories from P*sog*-*MS2-galK*-*lacZ-PP7*, and 1643 trajectories from P*sog*-*MS2-lacZ-PP7*. (2) A dataset of two *sna* promoter-based MS2 reporters from Pimmett et al. was used to compare promoter-specific transcription initiation kinetics^6^. This dataset comprised 237 single-cell trajectories, including 216 trajectories from a wild-type *sna* promoter reporter (P*sna-MS2-yellow*) and 21 trajectories from a TATA-box mutant reporter (P*sna-mutTATA-MS2-yellow*). (3) A live-imaging dataset from Chen et al. was used to investigate the relationship between transcription elongation dynamics and gene activity level^9^. This dataset comprised 69015 single-cell trajectories from six endogenously tagged gap-gene MS2 knock-in reporter groups, including 22428 trajectories from a *giant* (*gt*) intronic MS2 knock-in line (*gt*::24×MS2-intron), 10235 trajectories from a *hb* intronic MS2 knock-in line (*hb*::24×MS2-intron), 5131 trajectories from a *hb* 3’UTR MS2 knock-in line (*hb*::24×MS2-3’UTR), 19617 trajectories from a *knirps* (*kni*) intronic MS2 knock-in line (*kni*::24×MS2-intron), 5357 trajectories from a *Krüppel* (*Kr*) intronic MS2 knock-in line (*Kr*::24×MS2-intron), and 6247 trajectories from a *Kr* 3’UTR MS2 knock-in line (*Kr*::24×MS2-3’UTR). As verified by Chen et al., splicing has minimal effect on the above intronic reporter data because the gap genes are short. (4) A dataset of intron-derived MS2 signals from an engineered *LMNA* gene (TriTag-*LMNA*) in human HeLa cells from Xu et al. was used to demonstrate the ability of DeepDECONV to resolve RNA-processing kinetics^14^. This dataset comprised 12 single-cell trajectories from a clonal cell line, in which a TriTag (BFP version) cassette was integrated into the N terminus of one endogenous *LMNA* allele via CRISPR/Cas9-mediated knock-in. In this cassette, a 12×MS2V5 stem-loop array was embedded within an engineered intron of BFP.

### Generating synthetic datasets for model training and testing

The synthetic training dataset comprised 300,000 simulated trajectories with effective time durations ranging from 128 to 768 time steps. For each simulated trajectory, the transcription initiation sequence *I*(*t*) was generated as a random non-negative integer series, with the number of initiation events at each time step uniformly sampled from zero to five. The single-RNA contribution function *G*(*t*) was modeled as a trapezoidal kernel with variable rising and plateau durations (*T*_rising_ = 1−5 time steps, *T*_plateau_ = 0−20 time steps), followed by an instantaneous falling phase. The observed RNA signal *R*(*t*) was generated by convolving *I*(*t*) with *G*(*t*), adding multiplicative Gaussian noise with an amplitude of up to 5% of the instantaneous signal level, and normalizing the result to a fixed input range. The synthetic test dataset used for benchmarking was generated following the same simulation framework, but with fixed contribution-function parameters (*T*_rising_ = 5 time steps, *T*_plateau_ = 20 time steps) and varying noise level of up to 15% of the instantaneous signal amplitude.

### DeepDECONV model construction and training

DeepDECONV was designed as a dual-head autoregressive Transformer comprising three modules^16^ (Supplementary Fig. 1): (1) a preprocessing and positional encoding module, (2) a shared encoder for extracting global contextual features from nascent RNA fluorescence trajectories *R*(*t*), and (3) two task-specific decoders for inferring the transcription initiation time series *I*(*t*) and single-RNA contribution function *G*(*t*), respectively. Here, *R*(*t*) and *G*(*t*) are non-negative real-valued functions of time, whereas *I*(*t*) is a discrete non-negative integer-valued time series (*I* = 0, 1, 2, 3, …). The details of each module are described below.

In the preprocessing and positional encoding module, the input *R*(*t*) was transformed into a four-channel feature representation consisting of the raw signal, its first-order temporal difference, its log-transformed value ln(*R*(*t*)+1), and its squared value *R*^2^(*t*). This design enabled the encoder to capture both fine-scale fluctuations and broad dynamic trends across different expression ranges. These four channels were then layer-normalized and linearly projected into a shared Transformer representation space, followed by the addition of sinusoidal positional encodings.

Given these inputs, the shared Transformer encoder comprised six stacked layers, each consisting of a multi-head self-attention block followed by a position-wise feed-forward block. The attention block used learned linear projections to generate queries, keys, and values, followed by scaled dot-product attention, dropout, and residual addition. The feed-forward block first expanded the hidden representation by a factor of two, applied a ReLU activation, and then projected the result back to the original representation space, followed by dropout and residual addition. Layer normalization was applied before both the attention and feed-forward operations, resulting in a pre-normalization residual architecture.

The encoded representation of *R*(*t*) was then passed to two independent decoders, each of which autoregressively reused its previous outputs, re-entered with sinusoidal positional encoding, to infer *I*(*t*) and *G*(*t*) one time point at a time. Each decoder comprised six stacked layers, and each layer contained a masked self-attention block to enforce causal inference, a cross-attention block to attend to the full encoded trajectory of *R*(*t*), and a position-wise feed-forward block. Each decoder was followed by an independent output head consisting of a linear projection to an intermediate hidden layer, a ReLU nonlinearity, dropout, and a final linear projection that produced one scalar value per time point for *I*(*t*) or *G*(*t*).

Synthetic *R*(*t*), *G*(*t*), and *I*(*t*) pairs were used for model training, with *R*(*t*) serving as the encoder input and *G*(*t*) and *I*(*t*) as the two decoder targets. Prediction of *G*(*t*) was formulated as a continuous regression task and optimized using mean squared error. Prediction of *I*(*t*) was formulated as an ordinal regression task, in which the decoder output at each time point was mapped to an ordered set of initiation states through fixed cut points. The total loss was defined as the equally weighted sum of the regression loss for *G*(*t*) and the ordinal regression loss for *I*(*t*). Model parameters were optimized using Adam with an initial learning rate of 5 × 10^−4^, and the learning rate was decayed once per epoch using a step scheduler with decay factor *γ* = 0.5. Training was performed for 30 epochs with a batch size of 32 over 300,000 synthetic trajectories. The best-performing checkpoints were selected on the basis of the monitored coefficient of determination *R*^2^.

### Genetic-algorithm-based deconvolution

A genetic-algorithm-based deconvolution algorithm from previous literature was used as a control for comparison with DeepDECONV^7^. In this method, the single-RNA contribution function, *G*(*t*), was predefined as a trapezoidal kernel on the basis of the reporter-gene structure. The transcription initiation time series, *I*(*t*), encoded as a binary sequence, was then inferred by fitting the convolution of *I*(*t*) and *G*(*t*) to the observed RNA fluorescence trajectory using a least-squares objective and iterative optimization by a genetic algorithm.

### Cross-correlation analysis

For each single-cell data in the MS2/PP7 dual-color reporter dataset, DeepDECONV was applied independently to the MS2 and PP7 signals to infer the corresponding transcription initiation time series, *I*_MS2_(*t*) and *I*_PP7_(*t*), respectively. To quantify the temporal relationship between these two initiation time series, we computed the cross-correlation function as

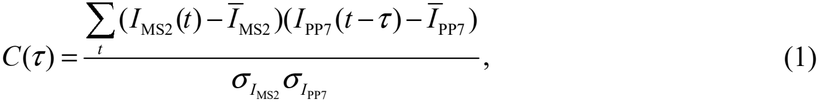

where τ denotes the time lag between the two signals. The lag time corresponding to the maximum of *C*(τ), denoted τ_0_, was extracted for each single-cell data. For each reporter construct with a distinct genomic distance *L* between the MS2 and PP7 cassettes, the mean τ_0_ was then calculated and used to estimate the elongation speed, *V*, by linear fitting *L* as a function of τ_0_.

### Statistical analysis of inter-initiation interval

To determine the transcription initiation kinetics of a promoter, we extracted the time interval (Δ*T*) between each two successive initiation events from every initiation time series. Single-cell data corresponding to the same promoter were pooled to estimate the survival function,

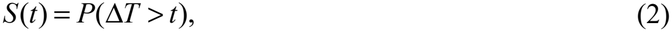

using the Kaplan–Meier method. Compared with direct fitting of the probability density function, survival-function analysis is more robust to sampling noise in the long-time regime and naturally accommodates right-censored observations caused by the finite imaging window.

This empirical survival function was then fitted to a multiexponential form,

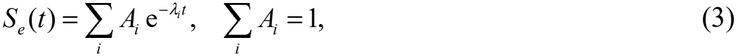

through constrained nonlinear optimization^6,8^. Specifically, to balance the contribution of short and long inter-initiation intervals, we minimized a combined loss function of the form

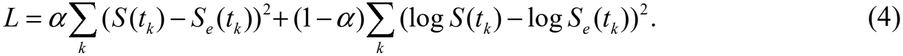

Here, the first term emphasizes the short-time regime, whereas the second term improves the fit to the long-time tail.

Such a multiexponential form indicates multiple kinetic time scales in the underlying transcription process. A common group of kinetic models satisfying such feature are multi-state telegraph models^6,7,17^. In the following, we describe how to relate the inferred multiexponential survival function to two specific telegraph models used in this paper.

#### (1) Two-state model

The simplest telegraph model is the two-state model, which assumes that the promoter randomly switches between an inactive OFF state and an active ON state with transition rates *k*_on_ and *k*_off_. Transcription initiation occurs only in the ON state with rate *k*_ini_, i.e.,

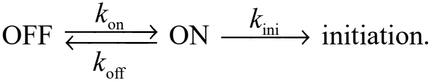

Defining *S*_OFF_(*t*) and *S*_ON_(*t*) as the survival probability of initiation events with promoter in OFF and ON states at time *t*, respectively, we wrote the time evolution of these survival probabilities as

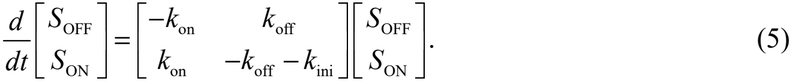

With initial conditions *S*_OFF_(0) = 0 and *S*_ON_(0) = 1, we solved this equation to get

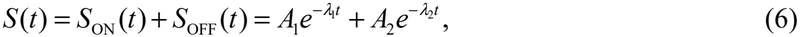

where 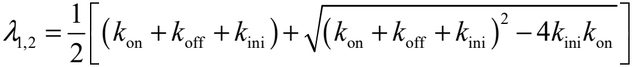 are the eigenvalues of the rate matrix, 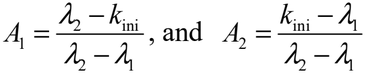.

Therefore, initiation time series fitting bi-exponential survival function suggests a two-state transcription kinetics, whose kinetic rates can be estimated from the fitting parameters of the survival function as

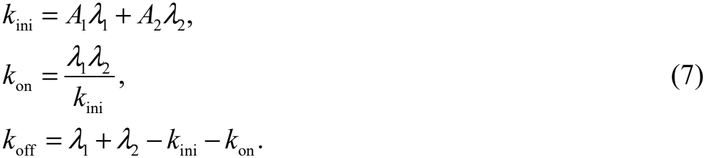

#### (2) Three-state model

Following the logic above, a tri-exponential survival function can be explained by three-state telegraph models, in which the promoter randomly switches among three distinct states (either ON or OFF) with specific transition rates. In this study, we focused on a specific class of three-state models widely used to describe promoter dynamics, in which the promoter sequentially transitions among two OFF states and one ON state, i.e.,

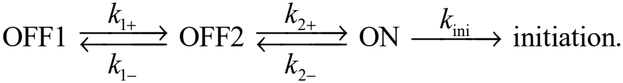

Here, *k*_1+_ and *k*_1−_ denote the forward and reverse transition rates between the OFF1 and OFF2 states, respectively; *k*_2+_ and *k*_2−_ denote the forward and reverse transition rates between the OFF2 and ON states, respectively; and *k*_ini_ is the transcription initiation rate of the ON state.

Defining *S*_OFF1_(*t*), *S*_OFF2_(*t*) and *S*_ON_(*t*) as the survival probabilities of initiation events with the promoter in the OFF1, OFF2, and ON states at time *t*, respectively, we wrote the time evolution of these survival probabilities as

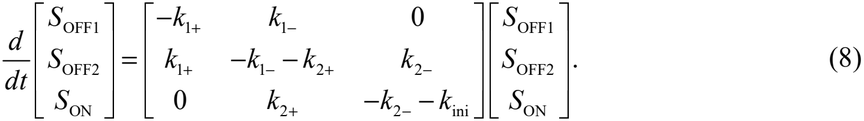

With initial conditions *S*_OFF1_(0) = 0, *S*_OFF2_(0) = 0, and *S*_ON_(0) = 1, we solved this equation to obtain

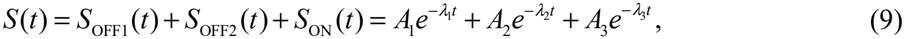

where λ_1_, λ_2_ and λ_3_ are the eigenvalues of the rate matrix, and *A*_1_, *A*_2_, and *A*_3_ are the corresponding mode amplitudes.

Although the analytical expressions for λ*_i_* and *A_i_* are cumbersome, these fitted parameters of the survival function can still be related to the kinetic rates of the model as follows. First, by rewriting *S*(*t*) in a matrix form, i.e., *S*(*t*) = **u***e***^K^***^t^***S**(0), with **u** = [1,1,1], **S**(0) = [0,0,1]^T^, and

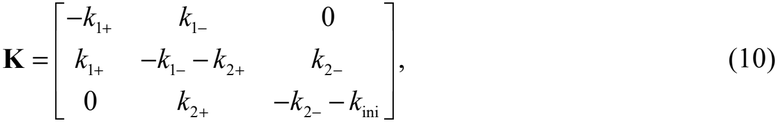

we computed the first-, second-, and third-order derivatives of the survival function at *t* = 0 as

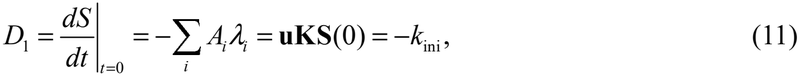

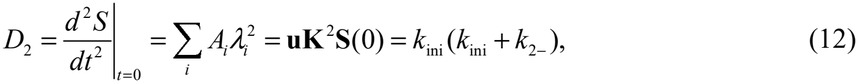

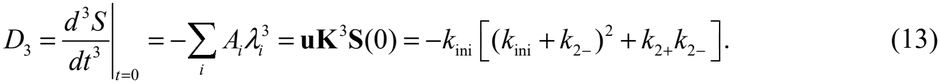

Second, we computed the trace and determinant of **K** as

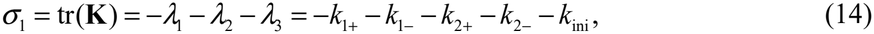

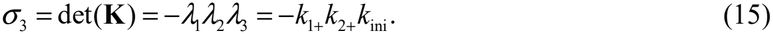

The kinetic rates of the model were then obtained as

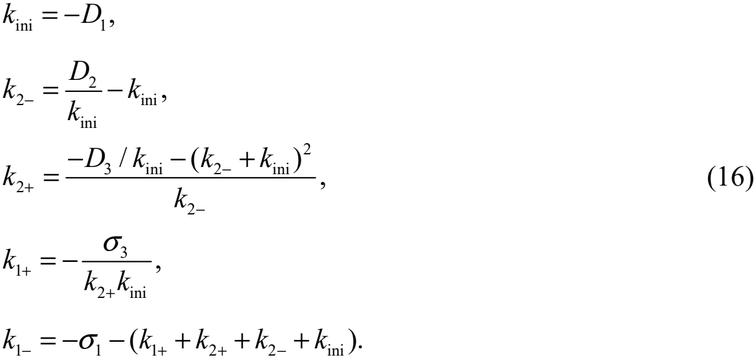

## Data availability

The published experimental datasets reanalyzed in this study were obtained from the original publications and redeposited at https://doi.org/10.5281/zenodo.20701316. Source data are provided with this paper.

## Code availability

Custom scripts for this study were implemented in Python using PyTorch and are available at https://github.com/Hsx-sky/DeepDECONV.

## Acknowledgements

We thank Hongtao Chen for valuable discussions. This work was supported by the National Natural Science Foundation of China (grant no. 12474194 to H.X., 32371507 to B.C.) and the National Key R&D Program of China (grant no. 2021YFA0910702 to H.X.). We gratefully acknowledge the computing resources provided by the Student Innovation Center at Shanghai Jiao Tong University, and we sincerely thank Liuyin Fan for the dedicated management and support of these resources.

## Author contributions

Conceptualization by S.Z. and H.X.; Methodology by S.Z.; Software by S.Z.; Formal Analysis by S.Z., H.X., H.B. and X.Y.; Investigation by S.Z. and H.X.; Writing – Original Draft by S.Z. and H.X.; Funding acquisition by H.X. and B.C.; Resources by H.X. and B.C.; and Supervision by H.X.

