## Supplemental Information for "DeepDECONV: Transformer-Based Decoding of Transcriptional Dynamics from Live-Cell Nascent RNA Signals"

### SUPPLEMENTARY

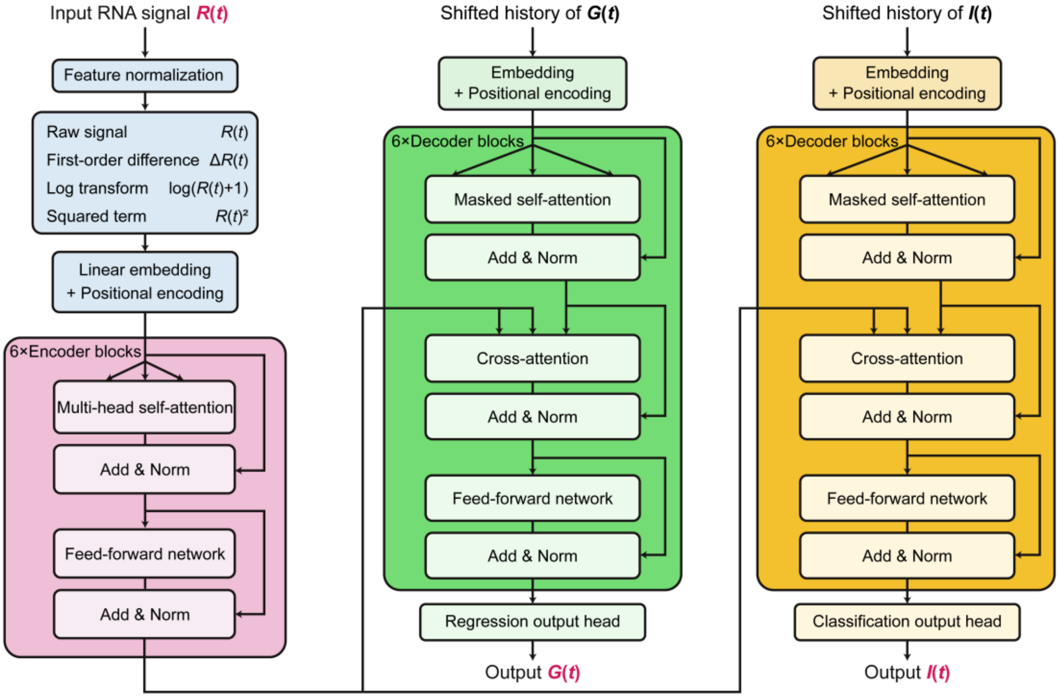


**Supplementary Fig. 1 | Detailed architecture of the DeepDECONV model.**

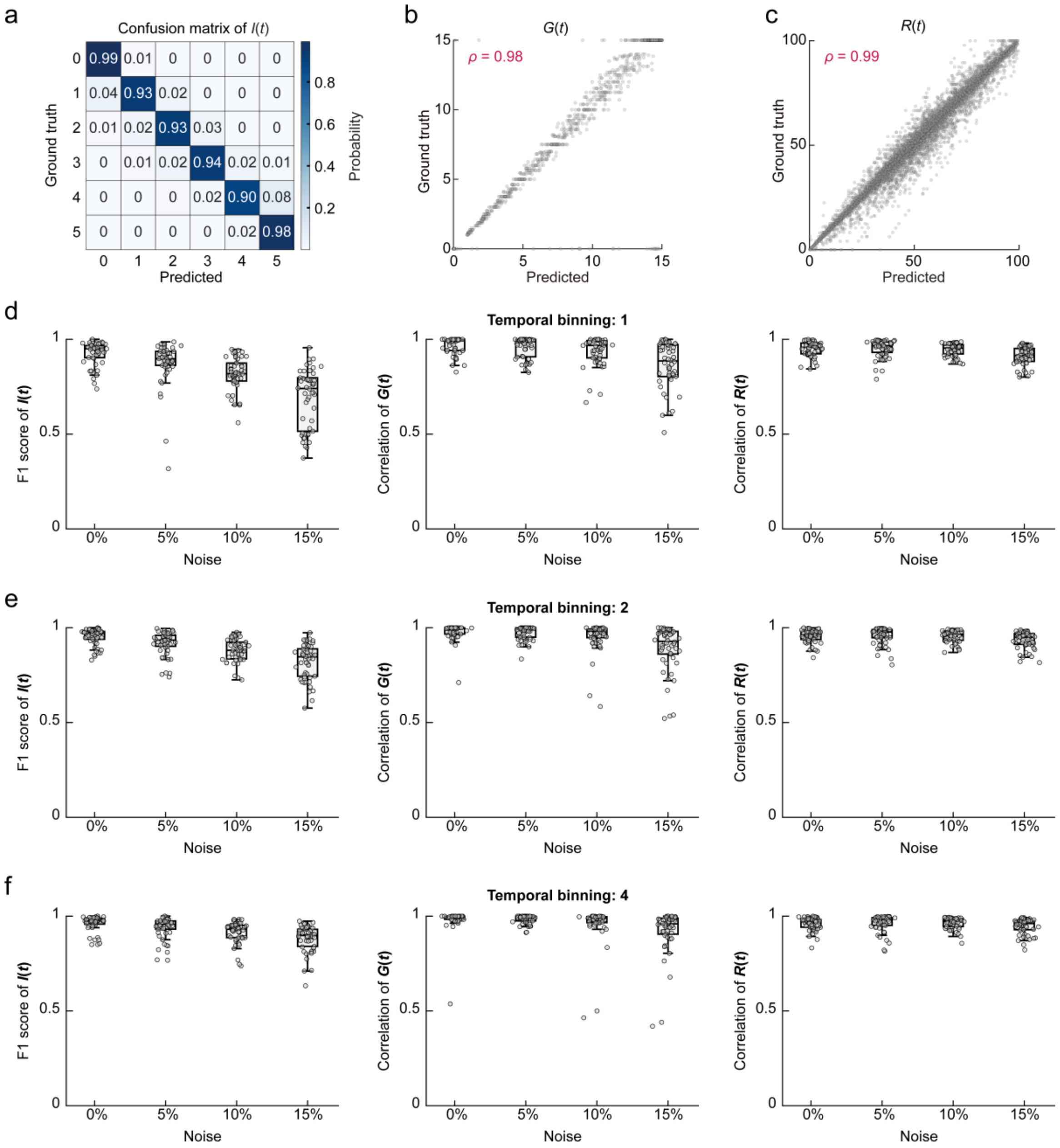



**Supplementary Fig. 2 | Benchmarking the accuracy and robustness of DeepDECONV on simulated data. a**, Confusion matrix comparing ground-truth and predicted transcription initiation event series on simulated test data. **b**, Scatter plot comparing predicted and ground-truth single-RNA contribution functions. **c**, Scatter plot comparing reconstructed and ground-truth nascent RNA signals. $\rho$ denotes the Pearson correlation coefficient. **a–c**, Results were derived from $n = 50$ randomly selected simulated trajectories without noise. **d–f**, Robustness of initiation event-series inference (left), single-RNA contribution-function inference (middle), and nascent RNA signal reconstruction (right) under different noise amplitudes and temporal binning conditions (binning = 1, 2, and 4 for **d**, **e**, and **f**, respectively). Higher noise levels (>10%) reduced DeepDECONV accuracy, which can be rescued by lowering the temporal resolution. Center lines, boxes, whiskers, and grey points indicate the median, IQR, 1.5×IQR, and individual data points, respectively. $n = 50$ randomly selected simulated trajectories for each noise condition.

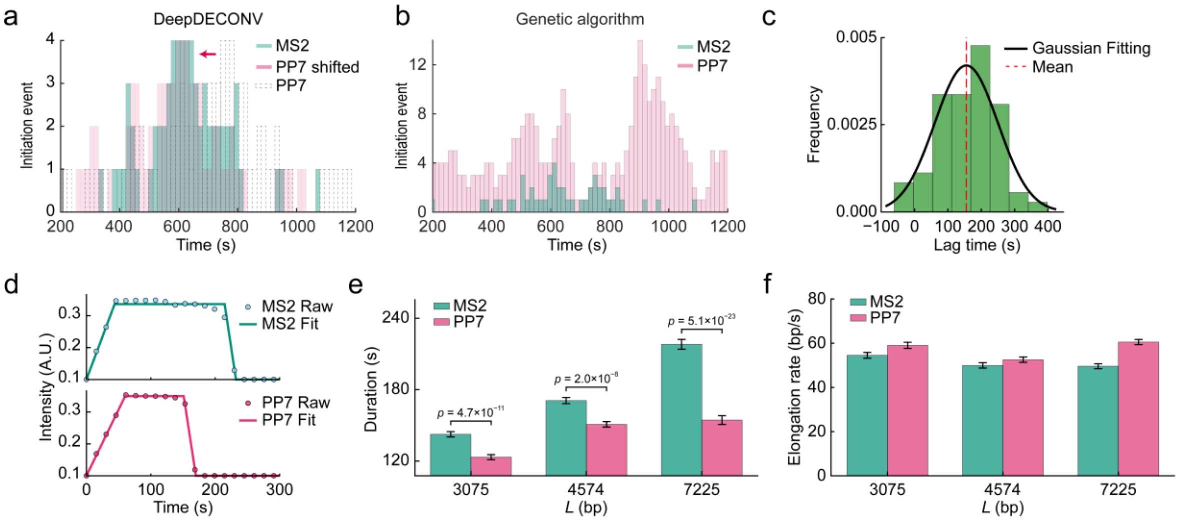


**Supplementary Fig. 3 | Dual-color validation of transcription initiation time series and single-RNA contribution functions. a**, Alignment of representative transcription initiation event series inferred by DeepDECONV from the MS2 and PP7 signals at a single gene locus. The PP7-inferred event series is shown before and after shifting by the optimal time lag. **b**, Representative transcription initiation event series inferred from the same MS2 and PP7 signals using a conventional genetic-algorithm-based deconvolution method with prespecified single-RNA contribution functions, showing less consistent correspondence between the two labels. **c**, Distribution of the optimal lag time between MS2- and PP7-inferred transcription initiation event series obtained by DeepDECONV. The histogram was fitted with a Gaussian function. $n = 2088$ single-cell trajectories from the P*sog-MS2-galK-lacZ-Gal4-PP7* reporter construct. **d**, Representative single-RNA contribution functions inferred from MS2 (top) and PP7 signals (bottom). Inferred values (dots) are fitted with trapezoidal functions (solid lines). **e**, Comparison of the duration of MS2- and PP7-inferred single-RNA contribution functions across reporter constructs with different inter-label genomic distances. $P$ values were calculated using a two-sided Wilcoxon rank-sum test. **f**, Elongation speeds estimated from the rising-phase durations of MS2- and PP7-inferred single-RNA contribution functions across reporter constructs. **e-f**, $n = 1643$, 1875, and 2088 single-cell trajectories for the P*sog-MS2-lacZ-PP7*, P*sog-MS2-galK-lacZ-PP7*, and P*sog-MS2-galK-lacZ-Gal4-PP7* reporter constructs, respectively.

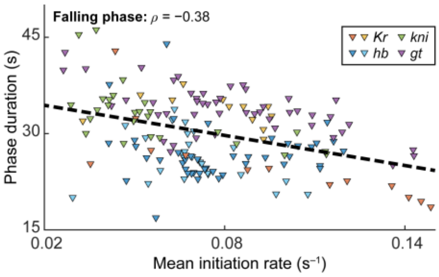


**Supplementary Fig. 4 | Relationship between the mean transcription initiation rate and the falling-phase duration of the single-RNA contribution function across six reporters from four gap genes.** Each point represents the mean value at one AP position for one reporter. This relationship is weaker than those observed for the rising and plateau phases of the single-RNA contribution function as shown in **Fig. 2f**. $\rho$ denotes the Pearson correlation coefficient. Results were derived from $n = 69015$ single-cell trajectories. Reporter details are provided in **Methods**.
